# When does PCA accurately represent population structure?

**DOI:** 10.64898/2026.12.19.775431

**Authors:** Ahmed Selim, John Novembre

**Affiliations:** Graduate Program in Biophysical Sciences, University of Chicago, Chicago, IL, USA; Department of Human Genetics, University of Chicago, Chicago, IL, USA; Department of Ecology and Evolution, University of Chicago, Chicago, IL, USA

## Abstract

Principal component analysis is routinely used to visualize population structure and to correct for it in genome-wide association studies, but the observed principal components are only estimates of the true axes of variation. Results from random matrix theory establish that an axis of variation is detected only when the strength of structure exceeds a threshold set by the numbers of samples and markers, but detecting the presence of an axis does not imply that the observed principal component accurately reflects that axis. Here, we combine a coalescent-based description of the genetic relatedness matrix with recent developments from random matrix theory to describe when principal components accurately align with the true axes of variation for arbitrary demographic histories and sampling schemes. For example, for two recently diverged populations, a high degree of alignment (cosine similarity *ρ* = 0.9) requires at least five times as many samples or independent markers as baseline detection does, and uneven sampling raises this requirement substantially. We additionally derive the conditions under which principal components reveal spatial structure, expressed in terms of the migration rate in one- and two-dimensional stepping-stone models. We test all our theoretical predictions against coalescent simulations and find close agreement in most cases. These results provide practical guidance on the numbers of samples and markers needed for principal components to reliably recover the true axes of variation for given hypothesized population histories.

**Author summary:** Principal component analysis (PCA) is among the most widely used tools in population genetics, both for visualizing population structure and for correcting for it in genome-wide association studies. Patterson et al (2006) showed that an axis of population structure is detected by PCA only when its strength exceeds a threshold set by the numbers of samples and markers. Detection, however, is different than an accurate estimate of the underlying axis of variation. Here, we apply recent results from random matrix theory regarding alignment between a true and inferred PC to derive thresholds for accurate recovery of population structure using PCA. We express these thresholds in terms of familiar quantities: the genetic differentiation between populations, the rate of migration across a landscape, and how evenly the populations are sampled. We find that accurately recovering an axis of structure requires considerably more data than detecting it, and that uneven sampling raises this requirement further. Our results offer practical guidance on the numbers of samples and genetic markers needed for PCA to be trusted.

## Introduction

Principal Component Analysis (PCA) is among the most widely used statistical tools in population genetics for describing population structure. Its two most prominent applications are providing model-free, low-dimensional visualizations of population structure [1, 2] and correcting for the confounding effects of such structure in genome-wide association studies (GWAS) [3, 4]. PCA was first applied to population-level allele-frequency data with a small number of genetic markers [5–8], and its use expanded rapidly with the growing availability of genome-wide single-nucleotide polymorphism (SNP) data by the mid-2000s [1]. The pervasiveness of PCA in population genetics is likely attributable to its simplicity, requiring only a genotype matrix as input, with algorithms that run efficiently on biobank-scale data [9–11]. With larger datasets, PCA can reveal structure at much finer scales [12], in some cases distinguishing between samples from geographic regions only tens of kilometers apart [13]. However, it is known from Random Matrix Theory (RMT) that certain conditions regarding the number of samples and markers (rows and columns of the data matrix) relative to the strength of structure have to be met for PCA to reliably reveal structure [reviewed in 14].

The principal components (PCs) are eigenvectors of the sample covariance matrix of individual genotypes [usually scaled per site to unit variance, a point we will return to; 1, 2], which we refer to as the genetic relatedness matrix (GRM). The GRM itself is an unbiased estimate of an underlying theoretical covariance matrix that is a function of genealogical history [2], whose eigenvectors are the true axes of variation that the PCs attempt to estimate. The sample eigenvalues and eigenvectors, however, are biased estimates of their theoretical counterparts, and RMT characterizes this discrepancy under idealized assumptions [14–17].

If samples are obtained from *K* extant subpopulations, the theoretical covariance matrix will have *K* “spike” eigenvalues (or *K* − 1 if the columns of the genotype matrix are centered to have zero mean), with the corresponding eigenvectors representing the true axes of variation [Fig 1; 1, 18, 19]. The remaining theoretical eigenvalues are small (and equal if all subpopulations have the same diversity), and their sample counterparts spread to form the “bulk” of the spectrum of the sample covariance matrix, a phenomenon known as eigenvalue spreading. For a given strength of population structure, each sample eigenvalue corresponding to a spike is either absorbed into the bulk, or separates from the bulk, with the transition—known in the RMT literature as the Baik–Ben Arous–Péché (BBP) phase transition—occurring once the numbers of samples and independent loci are sufficiently large [20]. In the case where a spike is absorbed by the bulk, the corresponding PC will be asymptotically orthogonal to the true axis of variation, but even when the eigenvalue separates from the bulk, the PC might still not perfectly align with that axis (Fig 1a), converging to it only as the number of independent SNPs grows, a phenomenon known as eigenvector inconsistency [15, 16].

**Fig 1.**
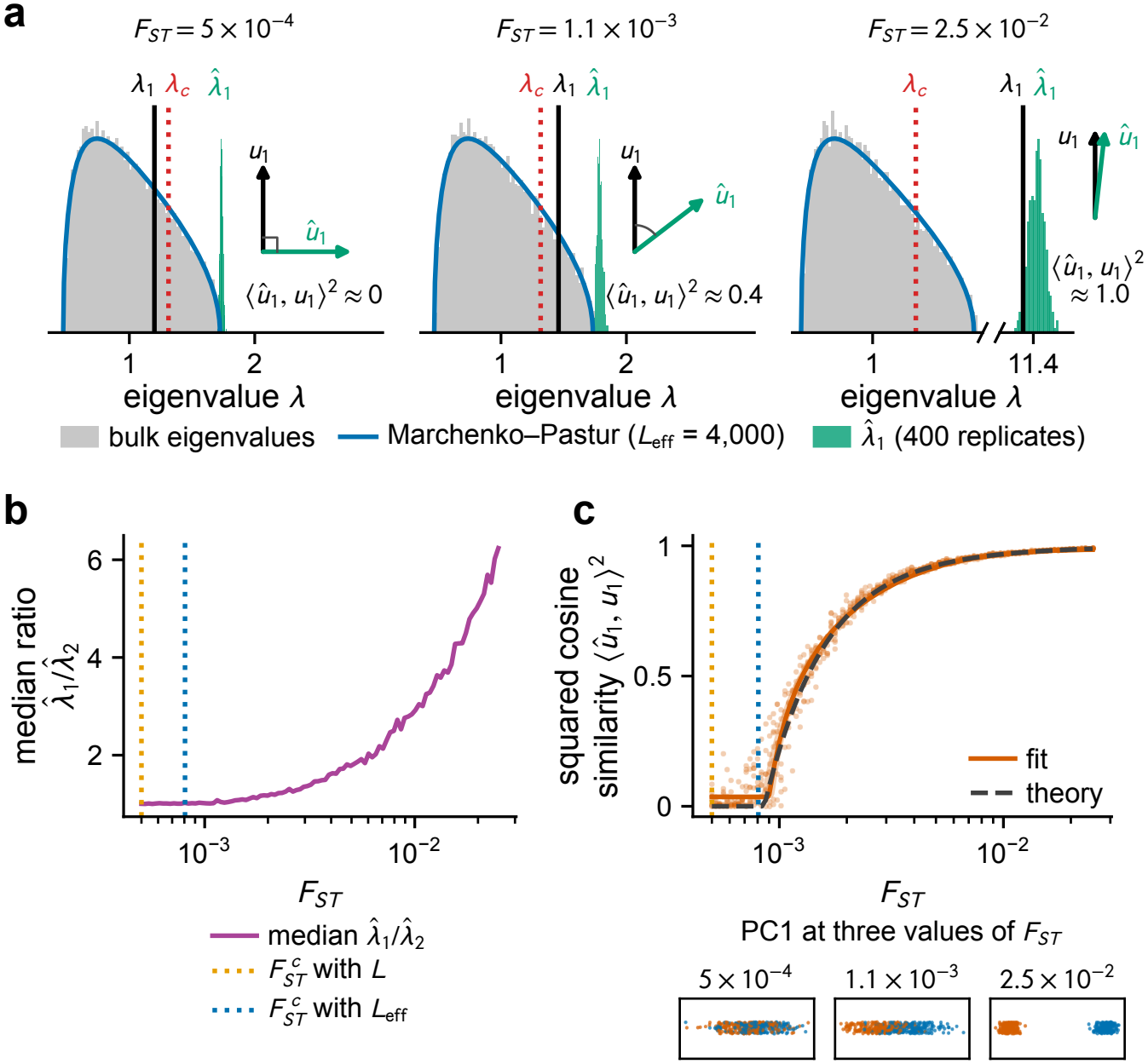
RMT phenomena reproduced for genotype matrices simulated under a two-population split. *n* = 400 diploid individuals were simulated at *L* = 10, 000 independent SNPs under different split times, corresponding to different values of *F*_*ST*_. **a)** Distribution of the eigenvalues of the sample covariance matrix at three values of *F*_*ST*_, where *λ*_1_ is the theoretical spike eigenvalue, 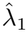 is the largest sample eigenvalue, and *λ*_*c*_ is the critical value of *λ*_1_ for detectability (all expressed relative to a bulk level of 1). The panels demonstrate the spreading of the *n* − 2 bulk eigenvalues, the absorption of 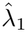 by the bulk when *λ*_1_ < *λ*_*c*_, and its gradual separation when *λ*_1_ > *λ*_*c*_, which is coupled with the gradual alignment of PC1 (*û* _1_) with the true axis of variation (*u*_1_). **b)** Median (over 8 replicates) of the ratio between the largest sample eigenvalue 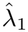 (the spike) and the second largest one 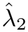 (the edge of the bulk), computed over a range of *F*_*ST*_ values. The ratio stays close to 1 before the BBP threshold is crossed, and begins to increase after, tracking the true theoretical eigenvalue (which increases with *F*_*ST*_). **c)** Squared cosine similarity between PC1 (*û* _1_) and the first theoretical eigenvector (*u*_1_) computed for 8 random samples of the genotype matrix at each value of *F*_*ST*_, showing an I-spline fit that closely matches the theoretical prediction from RMT (Eq 22). The bottom 3 insets show PC1 for three different values of *F*_*ST*_ : Below the BBP threshold (where the PC is approximately pure noise), slightly above the threshold (where the samples form two very noisy clusters), and well above the threshold (where the samples form two well-defined clusters, matching the true underlying theoretical eigenvector).

The separation of the spikes from the bulk of the spectrum has been the subject of previous studies that applied RMT results in the context of population genetics [1, 19]. Patterson et al. [1] showed the now well-known result that, if *n* diploid individuals are sampled at *L* independent SNPs from two recently diverged subpopulations separated by some value of *F*_*ST*_ (with equal sample sizes from each subpopulation), the largest eigenvalue of the sample covariance matrix will separate from the bulk only if 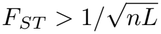. This result provided important intuition for practitioners regarding the limits of PCA in revealing fine structure, despite being derived for the specific demographic scenario of a simple two-population split. Bryc et al. [19] formalized this behavior further, proving that with sufficient sample sizes, it is possible to estimate the underlying number of subpopulations by counting the number of eigenvalues that separate from the bulk. They briefly alluded to the significance of studying the properties of sample eigenvectors (which are the estimated PCs), but stated that they are “notoriously difficult to analyze mathematically.” In practice, however, the PCs are the relevant observables that are further utilized for visualizing structure or correcting for stratification in GWAS, and quantifying the conditions under which the true axes of variation are well-estimated by the sample PCs is crucial.

In this paper, we combine the coalescent-based description of the theoretical GRM presented by McVean [2] with recent developments from RMT [21] to describe the conditions under which PCA accurately reveals the underlying axes of variation for a general demographic history and an arbitrary sampling scheme. This shifts the focus from understanding when structure is simply detected to identifying when it is reliably revealed by PCA. To do so, we present a general method to compute the spikes of the theoretical covariance matrix, which correspond to the strength of structure along each axis of variation. We then develop a framework that specifies the expected degree of alignment between an observed PC and the corresponding true axis of variation given a generic demographic history and sampling scheme, generalizing the condition of Patterson et al. [1]. We apply this framework to demographic scenarios that result in discrete as well as spatial population structure and validate our predictions using coalescent simulations. Together, these results clarify when PCs can be trusted as estimates of the true axes of variation, and provide practical guidance on the numbers of samples and independent SNPs needed to reach a desired accuracy for a given hypothesized population history.

## Theory and methods

Given a hypothesized demographic history, our goal is to derive the critical point of phase transition (below which no structure is detected, and the observed PC is pure noise), and the point at which the expected alignment between an observed PC and the true axis of variation exceeds some level, as a function of the total sample size, total number of independent SNPs, sampling proportions, and some demographic parameter that defines the strength of underlying structure. To do so, we need a way to compute the eigenvalues of the theoretical GRM given the proposed demography. McVean [2] showed that the theoretical GRM (*G*^0^), defined as the expectation of the sample GRM (*Ĝ*^0^), can be expressed in terms of mean pairwise coalescent times. We re-derive this result for completeness, using a different notation that simplifies later calculations.

For simplicity, following McVean [2], the derivations below assume that the observed genotypes are haploid, though the results can be extended to the diploid case straightforwardly (as we describe below). For validation, we simulate diploid genotypes and, as we show, validate that the diploid extension of the theory holds on the simulations.

Consider a genotype matrix *Z* ∈ {0, 1}^*n*×*L*^ of *n* haploids sampled at *L* independent bi-allelic SNPs, where *Z*_*il*_ = 1 if sample *i* has the derived allele at site *l* and 0 otherwise. Define the mean-centered version of *Z* as: *X*_*il*_ = *Z*_*il*_ − *p*_*l*_, where 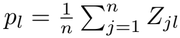. A centering matrix 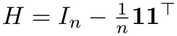 can be used to define the mean-centered genotype matrix as

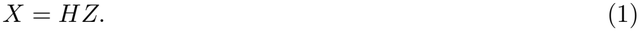

*Ĝ*^0^ can then be expressed more conveniently in terms of the matrix Δ that counts the fraction of *polymorphic* sites where each pair of samples differs, defined as 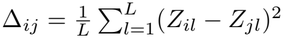. Expressing it this way highlights how PCA can be thought of as simply applying classical multidimensional scaling (MDS) on the matrix of pairwise genetic distance. We can then rewrite *Ĝ*^0^ as

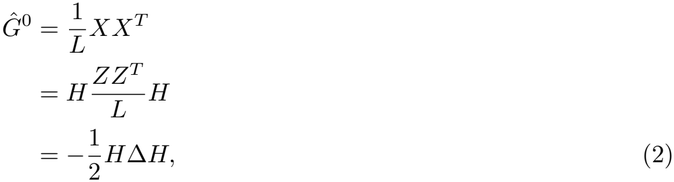

where the covariance of the un-centered genotype matrix is rewritten in terms of the matrix of pairwise differences. This follows from the fact that *H*(*L*Δ)*H* = −2*HZZ*^*T*^ *H*. The theoretical covariance matrix *G*^0^ = *E*[*Ĝ*^0^] can be found by computing *E*[Δ_*ij*_], which, under a low mutation rate, is known to be [2, 22, rederived in S1 Text, Section B1 for completeness]

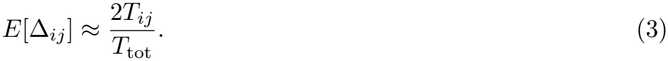

*T*_*ij*_ is the expected pairwise coalescent time of samples *i* and *j* under the given demography, and *T*_tot_ is the expected total branch length of a coalescent tree sampled from this demography. Therefore,

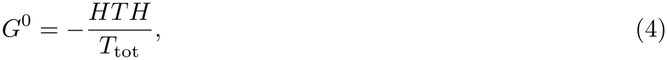

matching the expression derived by McVean [2], but expressed more explicitly with the centering matrix *H* factored out.

Without normalization, *G*^0^ has a nuisance scaling factor 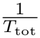 that is not trivial to compute for a general demography. We can alternatively define a normalized version of the genotype matrix, where it is normalized by the *pooled* average of pairwise differences.

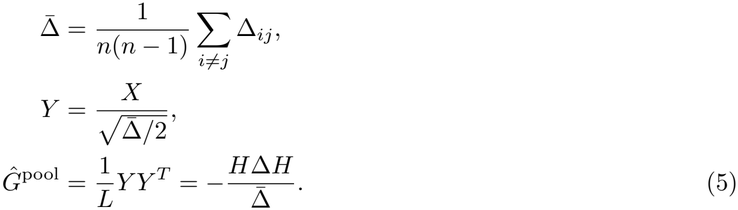

Under this normalization the theoretical GRM can be conveniently expressed as a function of mean pairwise coalescent times only. Since 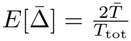, where 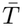 is the sample average of mean coalescent times 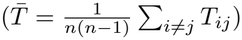, the theoretical GRM is given by

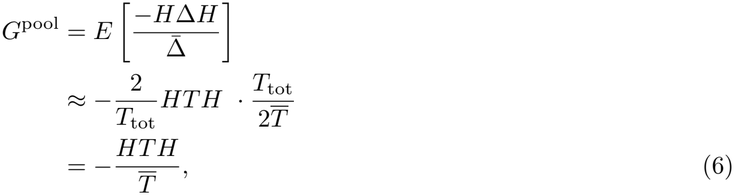

where the expectation of the ratio is approximated as the ratio of the expectations, an approximation that is valid for large *L*.

Note that this normalization is different from the per-locus normalization that is more standard in PCA, where each column of the genotype matrix is individually normalized by 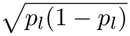. Normalizing by the pooled heterozygosity allows the theoretical GRM to be expressed purely in terms of the matrix of pairwise coalescent times, which is more tractable to analytically calculate for a variety of demographic models, and simple to numerically compute for more complex demographies.

If, on the other hand, the sample covariance matrix was computed with the columns of the genotype matrix each normalized to unit variance 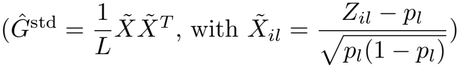, the corresponding theoretical covariance matrix would be given by

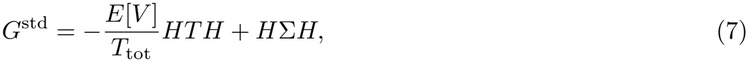

where 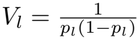 is the inverse of the heterozygosity at locus *l*, and Σ ∈ R^n×n^ : Σ_*ij*_ *≡* Cov(*X*_*il*_*X*_*jl*_, *V*_*l*_ | *S*_*l*_ = 1), with *S*_*l*_ = 1 indicating that site *l* is polymorphic. The second covariance term is not straightforward to compute, as it depends on the joint site-frequency spectrum, which is much more difficult to obtain than the mean pairwise coalescent times for a given demography. In this case, finding expressions for the theoretical eigenvalues of *G*^std^ given a general demography is intractable. For analytical tractability, we proceed with *G*^pool^ defined for genotype matrices that are only mean-centered and normalized by the *pooled* heterozygosity instead, in a similar vein to McVean [2] and Bryc et al. [19]. Using simulations with per-locus normalization, we find that if rare alleles are filtered out (which is usually done in practice), our theoretical results carry over to good approximation in most cases, likely because the second term in Eq (7) becomes negligible when only common variants are considered [supporting arguments on this theme can be found in the Appendix of 23].

### Spectral decomposition of the theoretical GRM under a generic demography and sampling scheme

Consider a demographic history with *K* extant subpopulations (demes), where 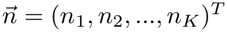 haplotypes are sampled from each subpopulation. Define *T* ^pop^ ∈ ℝ^K×K^ as the matrix of mean coalescent times between two samples from populations *a* and *b*. Specifically, for haplotypes *i, j* sampled from populations *a*(*i*), *a*(*j*), their mean coalescent time is given by 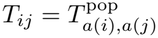. Note that the diagonal of *T* is zero (since the average coalescent time of a sample with itself is zero by construction), whereas the diagonal of *T* ^pop^ is non-zero and represents mean within-population coalescent times (which will also be denoted by the vector 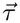). In this setting, *T* has a block structure given by

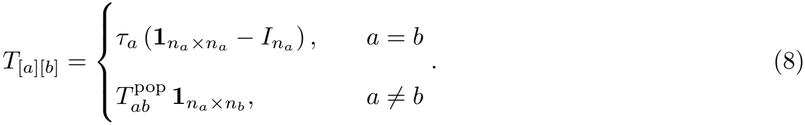

#### Theorem

If *T* has a block structure described by Eq (8), the spectrum of 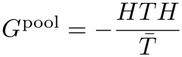 can be decomposed as

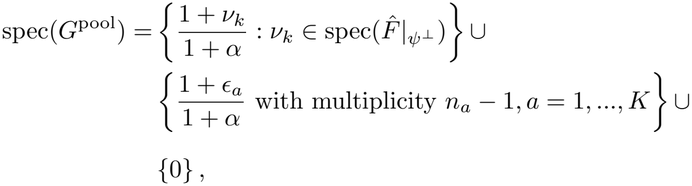

with (*ν*_*k*_,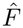, *α, ψ, ϵ*_*a*_) defined below. This theorem tells us that the *n* eigenvalues of *G*^pool^ can be decomposed into 3 sets. The first and most important set contains the *K* − 1 *structure* eigenvalues, or the spikes, with their associated eigenvectors being the axes of variation estimated by PCA. The structure eigenvalues (and associated eigenvectors) can be found by solving the smaller problem of diagonalizing the *K* × *K* matrix 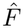, and discarding the trivial eigenvalue associated with an eigenvector *ψ*. The second set of eigenvalues represents the *floor* of the spectrum, and is important for specifying the exact detectability threshold. The final set contains the trivial zero eigenvalue with an associated eigenvector **1**_*n*_ that emerges due to the mean-centering operation.

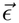 and *α* are all quantities with an intuitive meaning and are fully described in terms of population-level mean pairwise coalescent times *T* ^pop^ and sampling scheme 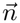. Given the following derived quantities (where *T* now refers to the population-based version *T* ^pop^):

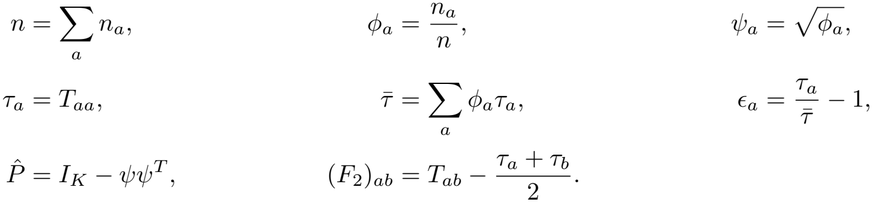

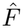 and *α* are defined as:

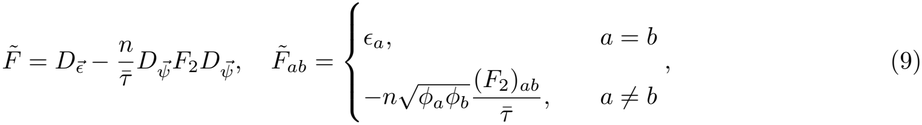

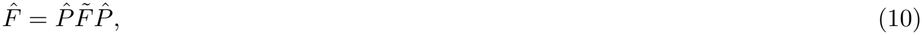

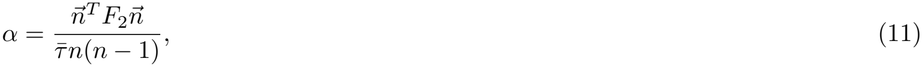

where 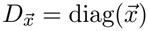. In these definitions, *ϵ*_*a*_ represents how much the diversity of population *a* (represented by its mean within-population coalescent time) differs from the average diversity of the populations 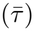 weighted by their sample sizes. *F*_2_ is the well-known *F*-statistic expressed in terms of mean pairwise coalescent times, and is a measure of how divergent two populations are [24, 25]. Matrices 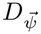 and 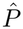 are defined by the sampling scheme. Therefore, 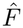 can be thought of as the matrix of expected *F*_2_ values between pairs of populations, with a diagonal representing how the diversity of each population differs from the sample mean, transformed in a manner defined by the sampling scheme. The structure eigenvalues that signify the strength of each axis of structure can be simply obtained by finding the *K* − 1 non-trivial eigenvalues of 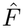. The floor eigenvalues, representing the within-population noise, are directly obtained from 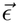, and will generically deviate from 1 by the extent to which each population*’*s diversity deviates from the mean diversity. The proof of this theorem is given in S1 Text, Section A1.

The theorem is stated for haplotypes. For a genotype matrix whose rows are *n* diploid individuals, with the two haplotypes of each individual sampled from the same population, the same decomposition holds, with *ϕ*_*a*_ now the proportion of *individuals* sampled from population *a, n* replaced by 2*n* in the definition of 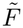 (Eq 9), and *α* replaced by 2*α* (S1 Text, Section A4). That is, *n* diploid individuals carry the structure of 2*n* haplotypes, while the floor eigenvalues are unchanged, and every other occurrence of *n* below, including the aspect ratio *γ* = *n*/*L*, refers to the number of rows of the genotype matrix. When all populations have the same diversity, each structure eigenvalue *ν*_*k*_ is therefore twice its haploid counterpart.

Note that 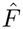 can also be written in terms of the matrix of expected pairwise *F*_*ST*_ between populations. Using the genealogical definition of *F*_*ST*_ 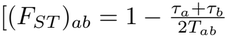 [26]] the elements of 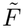 can be written as:

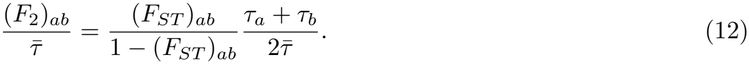

The structure eigenvalues can therefore be viewed as the eigenvalues of a *K* × *K* matrix of *F*_*ST*_ values, whose elements are scaled in a particular way due to unequal diversity and uneven sampling.

### Critical point of phase transition and expected cosine similarity expressed in terms of the spectrum of the theoretical GRM

The classical results from RMT summarized by Johnstone and Paul [14] that identify the point of phase transition and the expected degree of alignment between an observed PC and the true axis of variation depend on two assumptions that are violated in our case. First, the bulk eigenvalues are assumed to be identical, which is not true if subpopulations have different levels of diversity. Second, the columns of the data matrix are assumed to have unit variance. This is also not true in our case, since we have chosen to skip per-locus normalization for the sake of the analytical tractability of computing the theoretical eigenvalues (the case with per-locus normalization is examined through simulations only). We are therefore left with the problem of finding how the RMT results change as a result of non-identical bulk eigenvalues (or heteroskedasticity on the row side) combined with unequal variances of the data matrix (heteroskedasticity on the column side).

#### The separable spiked covariance model

Fortunately, results for this particular setting have been derived in the RMT literature by Ding and Yang [21]. The treatment of Ding & Yang rests on the primary assumption that the covariance of the data matrix is “separable”. An *n* × *L* data matrix *Y* has a separable covariance structure if

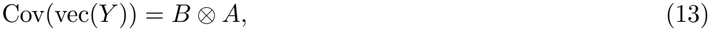

where *B* is a deterministic *L* × *L* matrix that defines the theoretical covariance between the columns of *Y*, and *A* is an *n* × *n* matrix for the theoretical covariance between the rows of *Y*. In our case, the SNPs are independent, so *B* is a diagonal matrix. *A* is the theoretical covariance between samples defined in Eq (6). For the separable covariance assumption to hold, the covariance between samples at each SNP *l* should be the same for all *l*, and only scaled by the entries *B*_*ll*_ that are related to the variance of column *l*. More precisely, we need

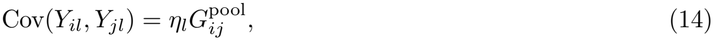

where *η*_*l*_ = *B*_*ll*_ is the *l*^th^ diagonal entry of *B*. Another way of viewing this assumption is that the covariance between two samples at a site segregating at frequency *p* only depends on *p* through the multiplicative factor *η*(*p*), and that *G*^pool^(*p*) is identical for all frequencies *p*. Admittedly, this does not hold for a general demography under the coalescent process. The separability of the covariance is therefore an approximation, but we show that employing the Ding & Yang framework that relies on this assumption still yields accurate approximations when verified against simulation experiments.

#### Deriving the detectability threshold and expected alignment by mapping to the Ding & Yang framework

The separable covariance assumption allows the mean-centered and rescaled genotype matrix *Y* (in the form 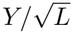, so that 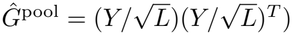 to be factored as

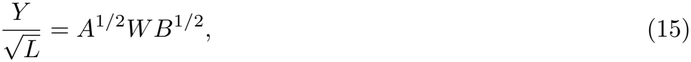

matching the Ding & Yang model, where *W* is a random noise matrix with *E*[*W*_*ij*_] = 0 and 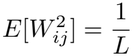. We show in S1 Text, Section A2 that a valid choice for *A* and *B* is:

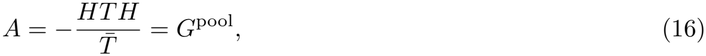

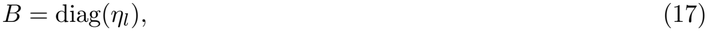

where *h*_*l*_ = *p*_*l*_(1 − *p*_*l*_) is the heterozygosity of locus *l*, 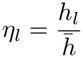, and 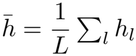 is the average heterozygosity.

All quantities of interest, such as the critical value at which a spike separates from the bulk and the expected cosine similarity between a PC and the true axis of variation (which is a standard measure used in RMT for the degree of alignment), are given by Ding & Yang as the solution of a system of coupled equations that involve the spectra of both *A* and *B*. In S1 Text, Section A3, we re-express this system in terms of the quantities that specify the two sources of heteroskedasticity, *ϵ*_*a*_ and *η*_*l*_, and show that expanding its solution in powers of *γ* Φ_1_(*ν*), where *γ* = *n*/*L* is the aspect ratio, leads to convenient approximations. In these approximations, the bulk eigenvalues of *A* enter through the functions

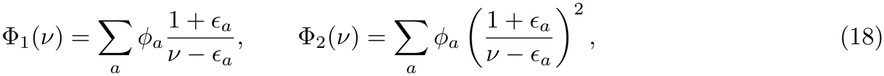

and the entries of *B* enter through the moments 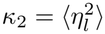 and 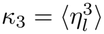 (averaged over SNPs), with 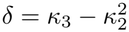. Specifically, they allow us to define an effective aspect ratio

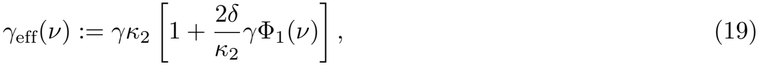

with which the point of phase transition and the expression for squared cosine similarity reduce to those of the generalized spiked covariance model described by Bai and Yao [27], but with *γ*_eff_ in place of *γ*:

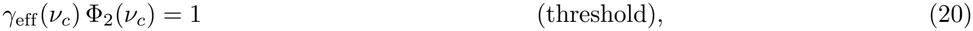

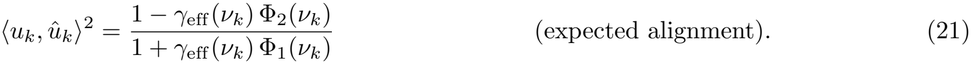

A structure eigenvalue *ν*_*k*_ of 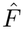 will separate from the bulk only if it exceeds the critical point *ν*_*c*_ that solves the first equation. If *ν*_*k*_ < *ν*_*c*_, the corresponding sample eigenvalue 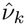 will be absorbed into the bulk, and the sample eigenvector *û*_*k*_ will be asymptotically orthogonal to the true eigenvector *u*_*k*_. If *ν*_*k*_ > *ν*_*c*_, the squared cosine similarity between *u*_*k*_ and *û*_*k*_ is found by plugging *ν*_*k*_ directly into the second equation.

#### Application to equal-diversity populations

When all populations have the same diversity (*ϵ*_*a*_ = 0 for all *a*), both equations reduce to an even simpler form, since Φ_1_(*ν*) = 1/*ν* and Φ_2_(*ν*) = 1/*ν*^2^. In fact, if the second term of *γ*_eff_ is neglected, which is valid whenever *γ* Φ_1_(*ν*) ≪ 1, the threshold reduces to the classical threshold 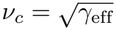, and the squared cosine similarity reduces to the classical expression

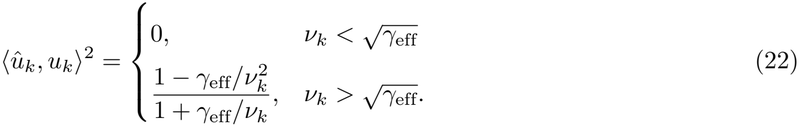

In that case, 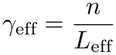, where

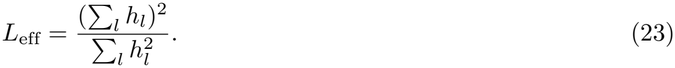

Despite being an approximation, this definition of *L*_eff_ is quite instructive. It shows that having SNPs with unequal variances reduces the effective number of SNPs, even when the SNPs are independent. In simulations of a panmictic population, the effective number of SNPs linearly increases with the raw number of independent SNPs, with a slope that is higher for lower sample size *n* (S1 Fig). Arriving at this expression for *L*_eff_ is reassuring: it is the Kish [28] effective sample size, with the per-locus variances as weights, and equals the effective number of chromosome segments of Goddard et al. [29] in the absence of linkage disequilibrium. This reduction in the effective number of SNPs pushes the critical value of detectability upward. We conjecture that a genotype matrix with per-locus normalization and rare variants filtered out, leaving *L*′ columns, behaves like a genotype matrix with pooled normalization and *L*_eff_ ≈ *L*′ (see S7 Fig, S8 Fig, and S9 Fig).

We can additionally define a simpler “crude” approximation for the strength of population structure *ν*_*ρ*_ (expressed in terms of the eigenvalue *ν*) that is needed for the cosine similarity to exceed some value *ρ*. Setting Eq (22) equal to *ρ*^2^ and approximating its denominator by 1, which is valid when *γ*_eff_/*ν*_*ρ*_ ≪ 1 (i.e. *ν*_*ρ*_ ≫ *γ*_eff_), gives

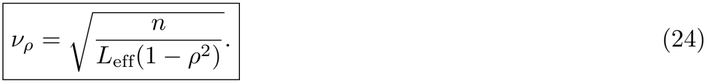

#### General procedure

With the ingredients developed so far, we can describe a procedure for computing the critical value for detecting structure, as well as the expected cosine similarity as a function of demographic parameters of interest, for a general demographic history. Given *n* diploid individuals sampled at *L* independent SNPs from *K* populations, with a fraction *ϕ*_*a*_ sampled from population *a*:

1. Construct the matrix 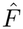 (Eq 10), with *n* replaced by 2*n* in the definition of 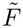 (Eq 9; S1 Text, Section A4), and compute its *K* − 1 eigenvalues that define the strength of each axis of structure. These eigenvalues *ν*_*k*_ are expressed in terms of demographic parameters 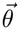 and sampling parameters *n* and 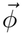. In the process, compute the excess diversity *ϵ*_*a*_ of each population.
2. Find *ν*_*c*_ that solves Eq (20). Express the condition *ν*_*k*_(*n*, 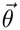, 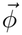) > *ν*_*c*_(*n, L*, 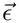, 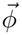) as a condition on a single parameter of interest. Alternatively, use the “crude” approximation of 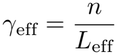, and define 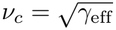
3. Write the squared cosine similarity in Eq (21) as a function of (*n, L*, 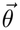,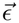, 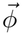). Invert the expression to find values of the demographic parameters for which the cosine similarity exceeds *ρ*. Alternatively, compute *L*_eff_ and use the “crude” approximate expression Eq (24) as a closed-form approximation.

### Empirical identification of critical points from simulated data

To verify the theoretical predictions, we conduct simulation experiments and obtain empirical fits for the cosine similarity as a function of some demographic parameter. Relevant points on this empirical curve are compared to the corresponding points obtained through the described theoretical framework. All simulated genotype matrices have rows corresponding to diploid individuals, and each experiment is conducted with and without per-locus normalization. Details of the simulations and of the curve fitting are given in S1 Text, Sections B3 and B4.

## Results

### The conditions under which PCA separates samples from two extant populations into well-resolved clusters

Johnstone and Paul [14] review three phenomena from RMT that are relevant to PCA: eigenvalue spreading, the BBP phase transition, and eigenvector inconsistency. We first verify via coalescent simulations that these three phenomena quantitatively hold for sample covariance matrices computed for diploid individuals simulated under a two-population split, with pooled normalization rather than per-column normalization (Fig 1).

In a two-population split scenario, the *n* × *n* theoretical covariance matrix has a single spike eigenvalue, with a corresponding eigenvector that separates the samples from the two populations into two clusters, and *n* − 2 identical eigenvalues that are close to 1. The corresponding set of *n* − 2 eigenvalues of the sample covariance matrix spreads around the value of 1. Expressing eigenvalues relative to the bulk, we denote the single spike by *λ*_1_ = 1 + *ν*_1_, its critical value by *λ*_*c*_ = 1 + *ν*_*c*_, and the largest sample eigenvalue by 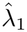. If the split time is recent (with a small between-population *F*_*ST*_) such that *λ*_1_ is lower than 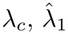 is distributed around the edge of the bulk, with the sample eigenvector orthogonal to the true axis of variation. Once *F*_*ST*_ is large enough for *λ*_1_ to exceed *λ*_*c*_, the sample eigenvalue separates from the bulk. If *λ*_1_ is not too far above the threshold, 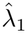 is distributed with a mean that is still biased upward, and the sample eigenvector (first PC) is not perfectly aligned with the theoretical eigenvector. The first PC only aligns well with the true axis of variation once *F*_*ST*_ is large enough that *λ*_1_ is well above the detection threshold. The BBP phase transition is shown more clearly in Fig 1b, where the largest sample eigenvalue starts to separate from the second largest one only beyond some critical *F*_*ST*_. The phenomenon of eigenvector inconsistency is shown in Fig 1c, where the alignment between the observed PC and the true axis of variation stays imperfect even above the detection threshold, and increases gradually as the strength of population structure increases for fixed values of *n* and *L*. One subtlety related to our choice of normalization is that the critical value *λ*_*c*_ and the Marchenko–Pastur distribution defining the bulk are specified by an effective number of loci, *L*_eff_ (Eq 23) rather than the actual number of independent SNPs *L* (Fig 1).

Patterson et al. [1] established the BBP phase transition point for detecting population structure in the case of two populations that recently diverged from each other, with McVean [2] reproducing the result by deriving the eigenvalue explicitly in terms of coalescent times.

We revisit this two-population example in a more general setting, where the two populations have unequal diversity (i.e. unequal within-population coalescent times, *τ*_1_ ≠ *τ*_2_), and are separated by some general *F*_*ST*_ defined by the mean coalescent time between them *T*_12_:

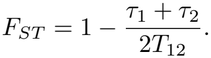

We additionally assume uneven sampling, with *nϕ*_1_ individuals sampled from population 1 and *nϕ*_2_ individuals from population 2. In S1 Text, Section A4, we show that the strength of structure described by the excess in the largest theoretical eigenvalue is

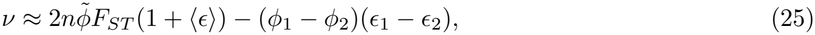

where 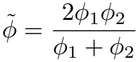 is the harmonic mean of the sample proportions, 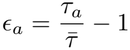 is the excess (or deficit) in the diversity of population *a* compared to the average diversity 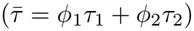, and 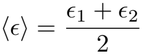is the average of this excess (which is only non-zero under uneven sampling, since 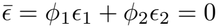 by definition).

This expression generalizes the result derived by McVean [2] beyond the population-split case to any two-population demography (where *τ*_1_ ≠ *τ*_2_). However, we argue that the simpler expression that ignores unequal diversity is the more relevant expression in the problem of detecting structure using PCA. Note that if *τ*_1_ and *τ*_2_ are vastly different, we would expect *F*_*ST*_ to also be very large, as any demographic scenario that results in very different diversities between the populations can only be realized if the level of differentiation between the populations is also high. In that case, *F*_*ST*_ will be well beyond the detection threshold, which is not our regime of interest. In the small-*F*_*ST*_ regime where there is a risk that PCA will not reveal the underlying structure, it is safe to neglect the *ϵ* terms in Eq (25). In that case, the level of differentiation (*F*_*ST*_) required to yield a cosine similarity *ρ* between PC1 and the true axis of variation is given by

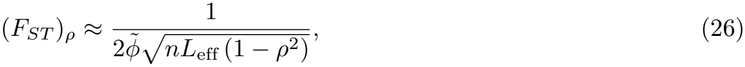

where setting *ρ* = 0 gives the critical point of detectability (*F*_*ST*_)_0_.

Two things follow immediately from this expression. First, unlike unequal diversity, uneven sampling can have a strong effect on detectability, as sampling one population 10× more than the other reduces the effective *F*_*ST*_ to about a third of its even-sampling value, tripling the detectability threshold. Second, the point at which the PC reliably reflects the underlying structure lags behind the detectability threshold by an approximate factor of 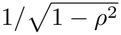, where *ρ* is the degree of alignment.

Fig 2 shows how the squared cosine similarity varies as a function of *F*_*ST*_ for genotype matrices simulated under a two-population split demography with the split time varied. We show the effect of varying the total number of samples *n* while holding the sample proportions *ϕ* constant, and that of varying the sample proportions while holding the total number of samples constant. In each case, our theoretical prediction for the point of phase transition (*F*_*ST*_)_0_ and the point (*F*_*ST*_)_0.9_ at which the squared cosine similarity exceeds 0.8, corresponding to a cosine similarity of *ρ* ≈ 0.9 (computed numerically using Eqs 20 and 21) both closely match the empirically observed points derived from the I-spline fits. Moreover, the cruder approximate solution for (*F*_*ST*_)_*ρ*_ (Eq 26) is quite close to the numerical solution, closely matching the empirical points as well (except for predictions of (*F*_*ST*_)_0.9_ in Fig 2b, which are biased downward). Therefore, Eq (26) serves as an extension to the classical Patterson et al. [1] result of 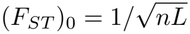, generalizing it to any two-population demography with low *F*_*ST*_, highlighting more explicitly the effect of uneven sampling, and, most importantly, including the expected degree of alignment between the observed PC and the underlying axis of variation through the parameter *ρ*. Finally, we repeated the same experiment with the columns of the genotype matrices normalized to unit variance and rare variants filtered out, and found that the theoretical predictions hold as well (S7 Fig).

**Fig 2.**
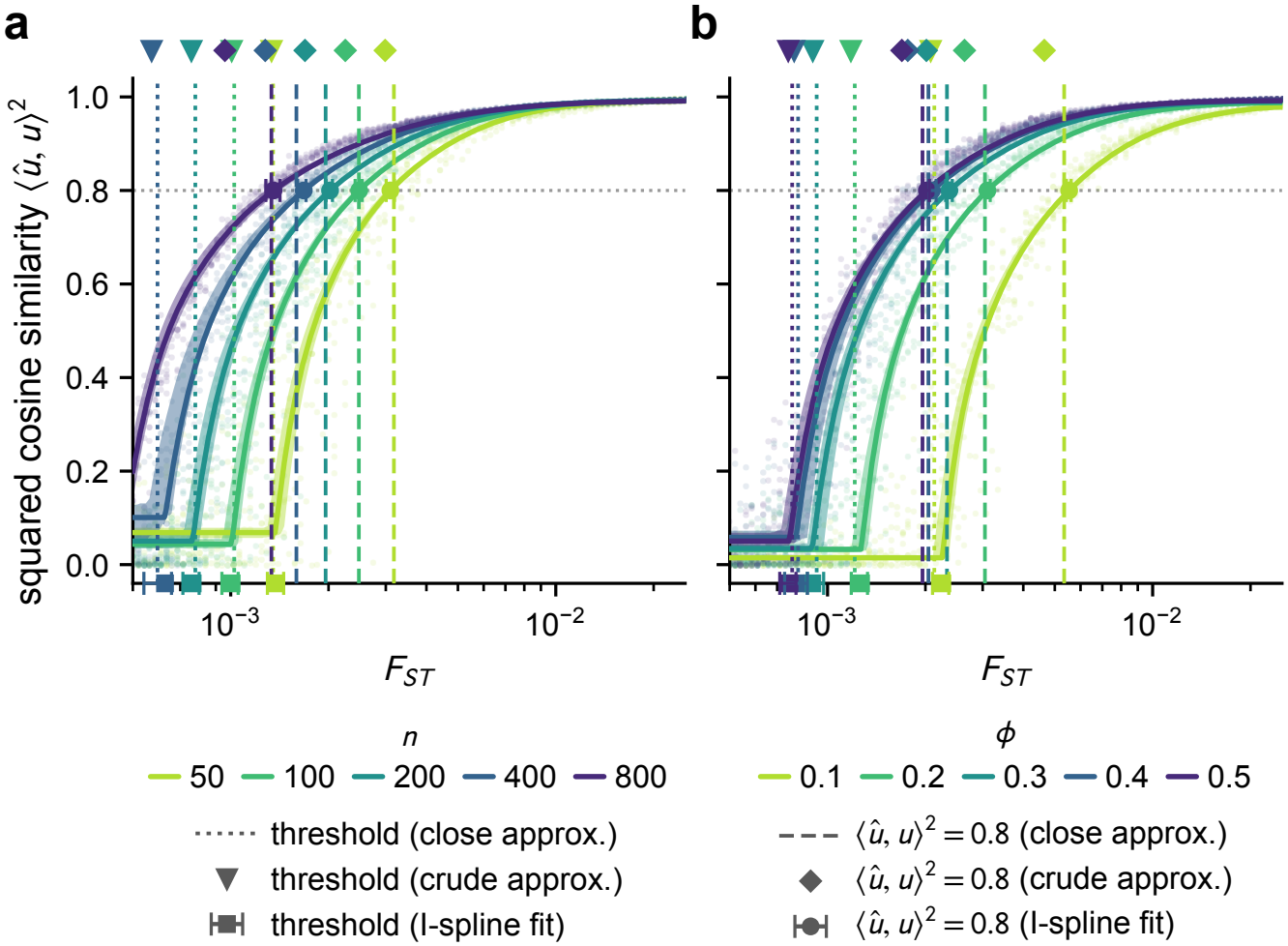
Empirical fits for the squared cosine similarity as a function of *F*_*ST*_ for the two-population split demography. At each value of *F*_*ST*_, 8 random samples of the genotype matrix are obtained, from which the squared cosine similarity between PC1 and the theoretical eigenvector is computed (shown by transparent scatter points), with solid lines showing the best I-spline fit. Vertical dotted and dashed lines show the theoretical (*F*_*ST*_)_0_ and (*F*_*ST*_)_0.9_ (the point of crossing a squared cosine similarity of 0.8) respectively, derived from an approximation that closely matches the exact solution (Eqs 20 and 21). The triangles and diamonds above them show the values derived from a cruder approximation (Eq 24 which leads to Eq 26). Squares and circles show the corresponding values derived from the I-spline fits, with error bars showing their bootstrap intervals. **a)** Varying the total number of sampled individuals, holding the sampling proportion fixed at 0.5 per population. **b)** Holding the total number of samples fixed at *n* = 200, and varying the proportion of samples *ϕ* obtained from population 1. *L* = 20, 000 in both panels.

### Extending the two-population case to two closely related populations within an arbitrary demography

The general two-population demography is a useful simple example to build a solid understanding of the factors that affect the detectability of structure by PCA, such as the strength of structure represented by

*F*_*ST*_ and the degree of biased sampling represented by 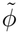. However, in practice, PCA is applied to samples obtained from multiple populations with an unknown demographic history. It is of interest to obtain analytical expressions for the detectability thresholds that would still be relevant even when the underlying history is unknown.

A realistic scenario that is analytically tractable is that of two closely related “sister populations” that exist within a general demographic background. In particular, consider the setting where individuals are sampled from *K* > 2 populations, and two of those populations (for which we use indices 1 and 2) are very closely related, such that they are equally related to all other populations. Specifically, *T*_1*c*_ ≈ *T*_2*c*_ for all *c* ∉ {1, 2}, and *τ* = *T*_11_ ≈ *T*_22_. We simulate genotype matrices for such a setting by adding a recent population split in the Yoruba population (YRI) in the three-population out-of-Africa demography [30, 31], whose other two populations are the European (CEU) and East Asian (CHB) populations. Fig 3a shows an illustration of this demography, with two examples of PC3 (which should separate the YRI subpopulations) computed under two levels of biased sampling (Fig 3b,c). In S1 Text, Section A4, we show that the excess eigenvalue associated with the axis of variation that separates the two sister populations is generally given by

**Fig 3.**
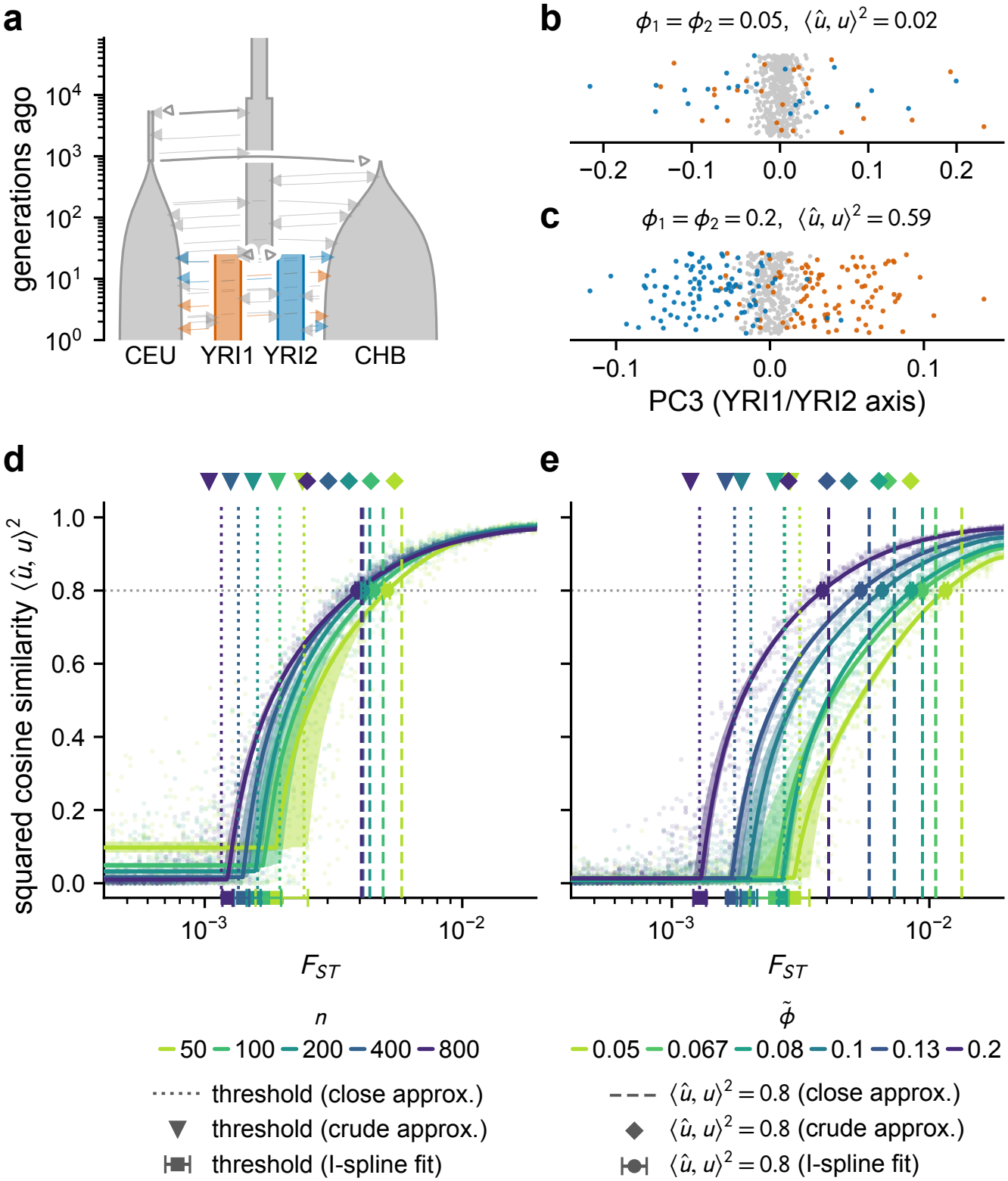
Detecting recent fine structure within the out-of-Africa demography using PCA. **a)** A schematic of the simulated demography. **b, c)** PC3 computed from genotype matrices simulated with split time between the sister populations *t* = 25 generations ago, corresponding to *F*_*ST*_ = 10^−3^ (*n* = 500 individuals, *L* = 70, 000 SNPs). *ϕ*_1_ and *ϕ*_2_ represent the proportion of total *n* obtained from YRI1 and YRI2. The rest of the samples are equally divided between CEU and CHB. **d, e)** Empirical fits to the observed squared cosine similarity between PC3 and the true axis of variation, as well as theoretical predictions obtained under a close and a crude approximation, with lines and markers as in Fig 2. The theoretical thresholds derived from the close approximations (Eqs 20 and 21) are close to the empirically derived threshold with a small bias. The detectability thresholds derived from the crude approximation (Eq 28, *ρ* = 0) are close to the empirically derived ones, but the points of crossing squared cosine similarity of 0.8 are severely biased. *ϕ*_1_ = *ϕ*_2_ = 0.2 is constant in **(d)**, *n* = 500 is constant in **(e)** and *L* = 20, 000 in both. In **(e)** the proportion of samples *ϕ* obtained from each of the two Yoruba populations is varied by choosing a pair of proportions from the set {0.05, 0.1, 0.2} to assign to the two Yoruba populations (the legend shows their harmonic mean 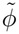). CEU and CHB are sampled evenly in all cases.

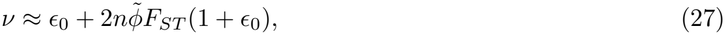

where 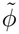 is again the harmonic mean of the sample proportions of the two sister populations, and 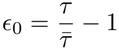 is the excess diversity of each sister population relative to the average diversity in the sample. This expression is exact when both sister populations are evenly sampled (*ϕ*_1_ = *ϕ*_2_), and has an error that is second order in the sampling imbalance otherwise. We verify this expression by simulations, showing that approximating it by the two-population version 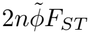 induces a non-negligible bias (S2 Fig). This expression indicates that the strength of structure relevant for detecting this axis of variation is scaled by 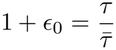 and shifted by *ϵ*_0_, which will strengthen the apparent structure if the sister populations are more diverse than the sample average, and weaken structure otherwise. Unlike the two-population demography, unequal diversity cannot be ignored in this case as it affects the strength of the spike as well as the bulk distribution. In the multi-population case, *ϵ*_0_ of the two sister populations is dictated by the diversity of other populations as well, so it can be large even with a small *F*_*ST*_ between the sister populations, unlike the two-population case.

In the same spirit as Eq (26), we write an expression for the approximate (*F*_*ST*_)_*ρ*_ as

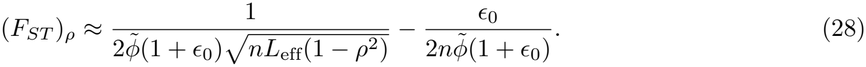

We test how well this approximation holds up by comparing it to numerically computed (*F*_*ST*_)_*ρ*_ obtained from solving Eqs (20) and (21), and the values obtained from the I-spline fits to observed cosine similarity values. We conduct the same two experiments as the two-population case, where the total number of samples is varied with the sampling scheme held constant (*ϕ*_YRI,1_ = *ϕ*_YRI,2_ = 0.2, *ϕ*_CHB_ = *ϕ*_CEU_ = 0.3), and the sampling proportions for the two sister populations (*ϕ*_YRI,1_, *ϕ*_YRI,2_) are varied with the total number of samples held constant (*n* = 500). The numerical solutions to the threshold values of *F*_*ST*_ obtained from the close approximations match the empirically derived ones well. However, they overestimate the point where the squared cosine similarity exceeds 0.8: the empirical crossing occurs at an *F*_*ST*_ that is 4–13% lower than predicted, with the largest bias when the sister populations contribute few samples (small *n* or small 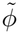). This is likely due to a violation of the separable covariance assumption underlying Eqs (20) and (21), as the per-locus heterozygosities of the African and non-African populations are not proportional to one another, so the noise variance does not factorize into a population term and a locus term. The cruder approximation (Eq 28) seems to work only for the threshold (*F*_*ST*_)_0_, and fails to accurately predict the point where the squared cosine similarity exceeds 0.8, even more severely than in the two-population case. The more general expression for cosine similarity that uses Φ_1_(*ν*) and Φ_2_(*ν*) (Eq 21) seems to be more relevant in this case where diversity is unequal and sampling is uneven. When the experiment is repeated with normalized columns of the genotype matrix and rare variants filtered out, the theoretical thresholds still hold approximately, but the mismatch in the point where the squared cosine similarity exceeds 0.8 is even more severe, especially for small 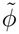 (S8 Fig).

### The conditions under which PCA reveals spatial structure under homogeneous migration

One of the main appeals of PCA is its ability to reveal continuous structure as well as discrete structure, and spatial structure is one of the most prevalent sources of continuous structure in natural populations [32–34]. When PCA is applied to a spatially structured population under certain conditions, the largest PCs tend to align with the geographic location of the samples, with the subsequent PCs reflecting structure at finer spatial resolution [35, 36]. Specifically, when the covariance between samples depends only on the geographic distance between them and there is uniform sampling across space, the eigenvectors of the resulting theoretical covariance matrix were shown to be the columns of 1D/2D discrete cosine transform (DCT) matrices, which are 1D/2D sinusoidal functions of increasing frequency [36].

To obtain informative analytical expressions like those in Eqs (26) and (28), we consider the one-dimensional and two-dimensional stepping-stone models, where subpopulations (demes) are arranged on a chain in 1D or a grid in 2D, with a constant per-generation migration rate *m* between each pair of neighboring demes. We assume that each deme has the same population size *N*_*e*_, and define a population-scaled migration rate *M* = 4*N*_*e*_*m*. Fig 4 shows examples of PCA applied to genotype matrices simulated under 1D and 2D stepping-stone models with different migration rates.

**Fig 4.**
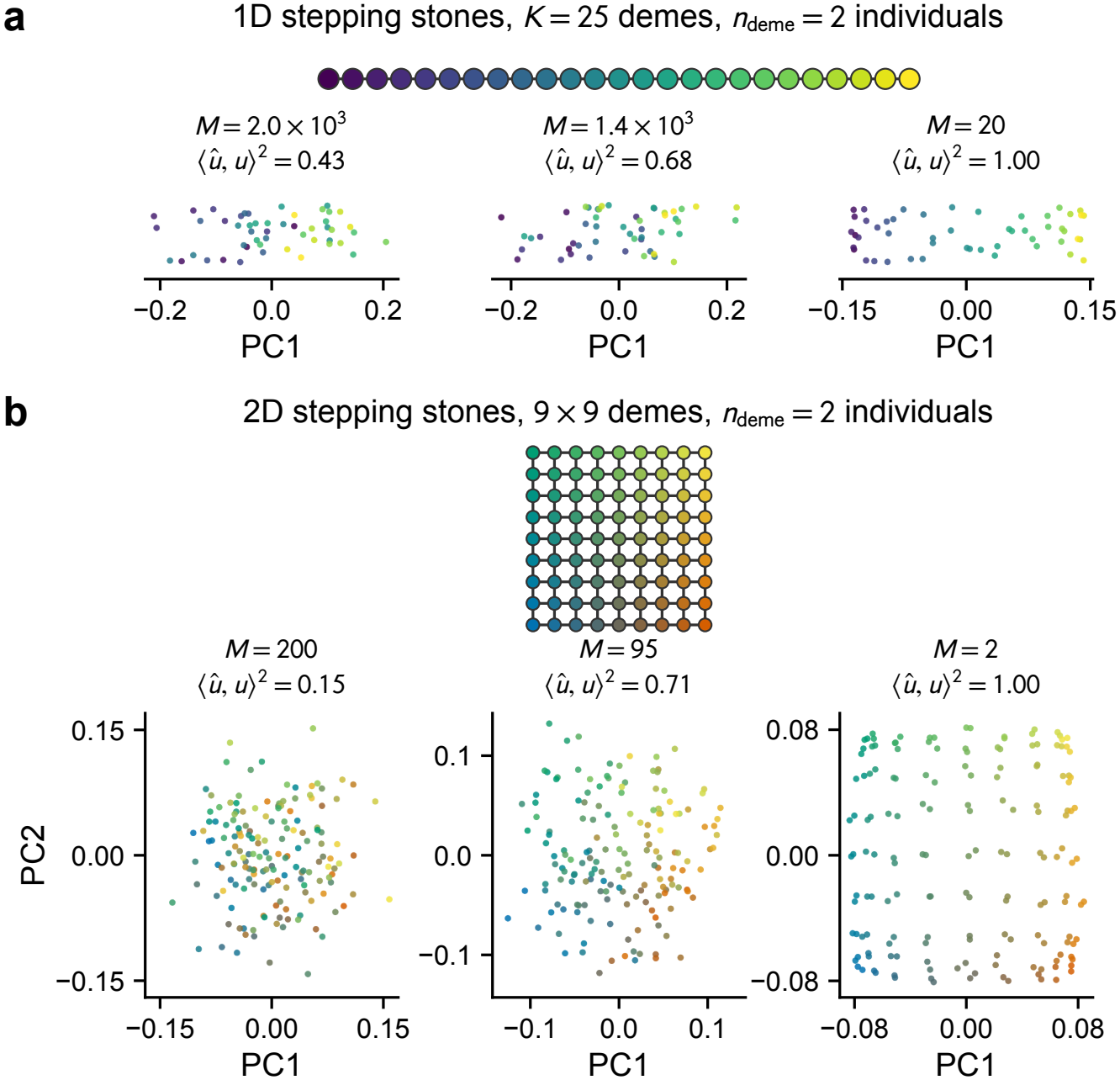
Detecting spatial structure using PCA under stepping-stone models. **a)** PC1 shown for genotype matrices simulated under the one-dimensional stepping-stone model with three different migration rates (*N*_*e*_ = 4, 000 for each of the 25 demes). As migration rate decreases, the signal for spatial structure is stronger, and PC1 resolves the linear spatial structure more accurately. **b)** PC1 vs PC2 shown for genotype matrices simulated under the two-dimensional stepping-stone model (*N*_*e*_ = 1, 000 for each of the 81 demes). Similar to the 1D case, spatial structure is more clearly resolved for lower migration rates. The squared cosine similarity between the PCs and the theoretical eigenvectors is shown above each panel. *L* = 10, 000 in all cases.

When migration rates are very high, PCs are almost pure noise, similar to the very low *F*_*ST*_ case. At intermediate migration rates, PCA can reveal large-scale spatial structure (such as large-scale north-south/east-west gradients in PC1/PC2) but fails to reveal finer-scale spatial patterns. Only when the migration rate is below a particular point do the PCs accurately correlate with geographic location (or, more accurately, correlate with the underlying theoretical eigenvectors which themselves correlate with geographic location).

In S1 Text, Section A4, we derive analytical expressions for the excess in the eigenvalue corresponding to PC1 in 1D and PC1/PC2 in 2D (the first two eigenvalues are degenerate in 2D) under even sampling, where *n*_deme_ diploid individuals are sampled from each deme. The expression is identical in the 1D and 2D case, and is given by

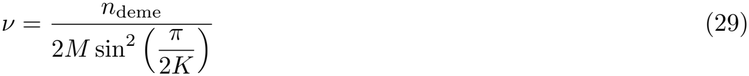

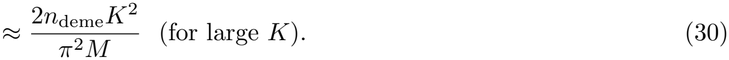

The only difference is that the total number of demes is given by *K* in 1D and *K*^2^ in 2D. We verify this expression using genotypes simulated under different migration rates, with different numbers of samples per deme (S3 Fig). An expression for the point at which the cosine similarity between the spatial PC and the theoretical eigenvector (which correlates with spatial location) exceeds *ρ* can thus be written in terms of *M*

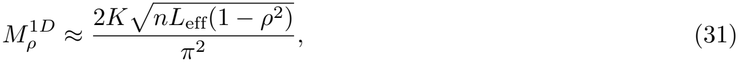

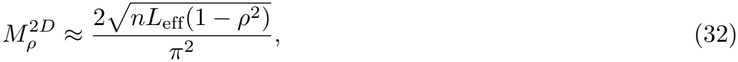

where *n* = *n*_deme_*K* in 1D and *n* = *n*_deme_*K*^2^ in 2D, hence the extra factor of *K* in the 1D case. These expressions can also be written in terms of the pooled *F*_*ST*_, whose relationship with *M* is derived in S1 Text, Section A4 for the 1D and 2D cases. Specifically,

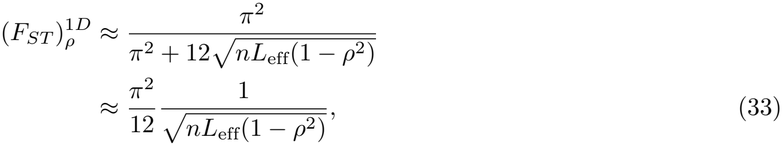

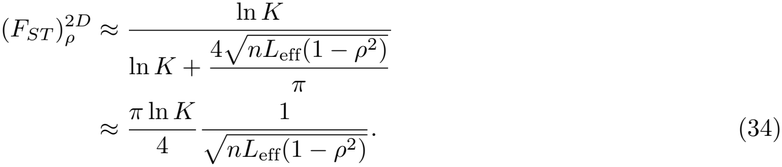

These expressions are quite similar to the expression derived for the two-population case Eq (26), with an additional multiplicative factor that depends on the geography. The 2D expression uses the large-*K* approximation of the pooled *F*_*ST*_ and underestimates it by about a factor of 2 for the 9 × 9 grid simulated here (S1 Text, Section A4). For a finite grid, the exact relationship between *M* and *F*_*ST*_ is obtained from Eq (B9) in S1 Text.

Fig 5 shows that the theoretical point of crossing squared cosine similarity of 0.8 (derived from Eq 21) agrees remarkably well with the empirical points derived from the I-spline fits. The point of phase transition can only be compared for the two smallest sample sizes in 2D (*n*_deme_ = 1 and *n*_deme_ = 2 individuals per deme), where the theoretical threshold (derived from Eq 20) also matches the empirical one. In all other cases, including all of the 1D cases, structure is detectable over the whole range of simulated migration rates. In the 1D case, the points of crossing 0.8 obtained from the crude approximation Eq (31) agree quite well with the numerically derived ones. However, in 2D, the agreement of the crude approximation Eq (32) only holds for the detectability point and does not hold well for the point of crossing 0.8 squared similarity, which is a pattern that has been observed in other examples above (e.g. Fig 3). Again, we show in S9 Fig that the results hold with standardized genotype matrices (with rare variants filtered out).

**Fig 5.**
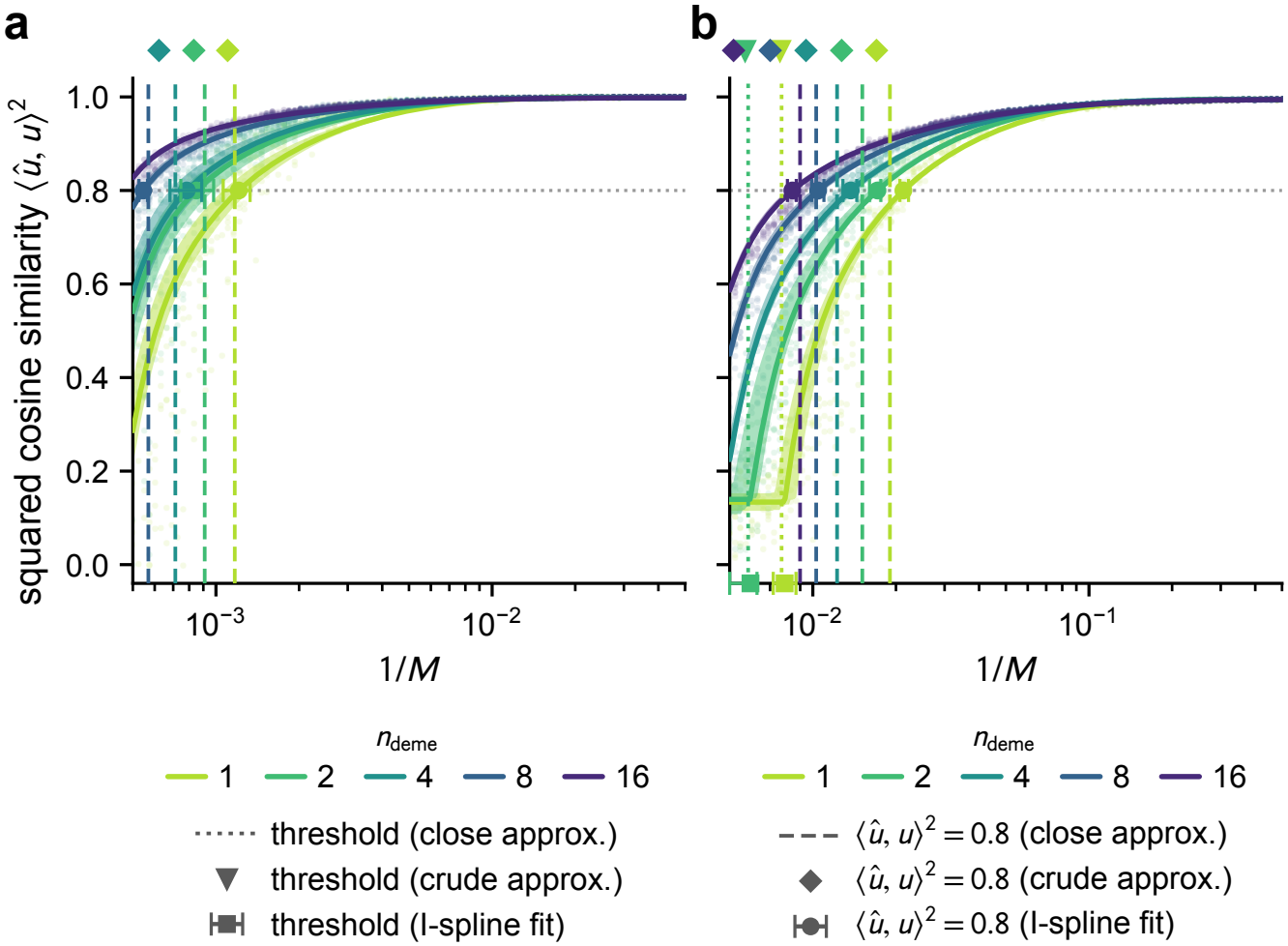
Squared cosine similarity as a function of 1/*M* for homogeneous stepping-stone models (*K* = 25 demes in 1D, 9 × 9 demes in 2D, *L* = 10, 000). Squared cosine similarity is computed against the first PC in the 1D case **(a)** and against the first two PCs (Procrustes aligned) in the 2D case **(b)**, where the average is taken. Observed squared cosine similarity is shown by transparent scatter points, with solid lines showing the best I-spline fit, and lines and markers as in Fig 2. The theoretical phase transition value, in terms of 1/*M*, falls within the plotted range only for *n*_deme_ = 1 and *n*_deme_ = 2 in **(b)**, where both the close approximation Eq (20) and the crude approximation Eq (32) match the empirical transition point. For the point at which the squared similarity reaches *ρ*^2^ = 0.8, both the close and crude approximations work well for the 1D case, while the crude approximation is biased in the 2D case. The close approximation Eq (21) accurately matches the value derived from the I-spline in all cases.

Deriving the detectability thresholds under the stepping-stone models with even sampling and homogeneous, equilibrium migration is insightful in itself for understanding when spatial structure in an idealized scenario is revealed using PCA. However, these simple expressions are expected to change under more realistic migration patterns and sampling scenarios. Our framework offers a promising avenue to study the spectral properties of spatially structured genotype matrices under such general scenarios, though closed-form expressions are not available in general. For example, sparse sampling of demes was found to affect the alignment of the top PCs with geography mainly by distorting the theoretical eigenvectors rather than affecting the strength of spatial structure (S1 Text, Section B5, S4 Fig and S5 Fig).

### Non-monotonic alignment of the top PCs with geography under recent spatial structure

The stepping-stone results presented above assume that migration has been ongoing long enough for the spatial pattern of coalescent times to have equilibrated. We conduct a simulation experiment in which this is not the case. An ancestral panmictic population splits, *t* = 500 generations ago, into a panmictic population A and a spatially structured population B, where the latter is arranged as a 9 × 9 grid of demes with homogeneous migration (Fig 6a). Of *n* samples, a fraction *ϕ*_*B*_ is drawn from the spatially structured population B, evenly across its demes, while the rest is drawn from the panmictic population A. PC1 separates A from B, so we measure the squared cosine similarity between the observed PC2/PC3 subspace 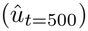 and the top two spatial modes under equilibrium migration 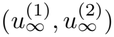, which align with geography.

**Fig 6.**
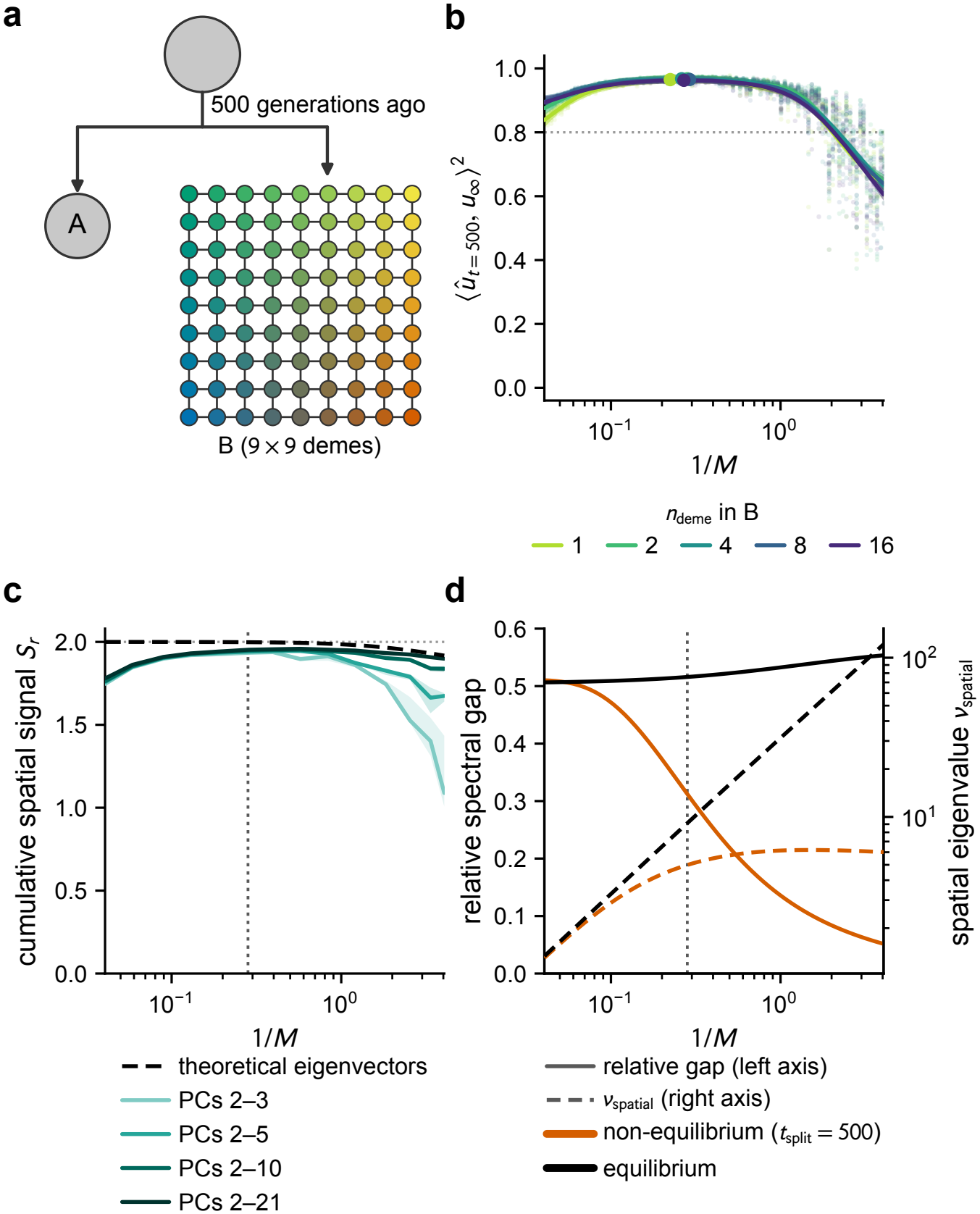
Alignment of PC2/PC3 with geography under recent spatial structure. **a)** A schematic of the simulated demography with recent spatial structure. **b)** Empirically computed squared cosine similarity between PC2/PC3 and the first two axes of variation under equilibrium migration (after Procrustes alignment), for different numbers of individuals sampled per deme of B (*n*_*B*_). Points are simulation replicates, solid lines are smoothing-spline fits, and dots mark their maxima. Alignment with geography increases as migration decreases, up to a point beyond which it declines. *ϕ*_*B*_ = 0.5, *L* = 10, 000. **c)** Total projection *S*_*r*_ of PCs 2 to *r* onto the subspace spanned by the first two eigenvectors of the equilibrium stepping-stone model (*ϕ*_*B*_ = 0.5, *n*_*B*_ = 4, *L* = 10, 000). At weak migration PC2/PC3 capture progressively less of the signal while wider sets of PCs retain it: the signal is redistributed, not lost. The dashed line is the same projection for the noise-free theoretical PC2/PC3, which remain mostly undistorted. The vertical dotted line in **(c)** and **(d)** marks the maximum in **(b). d)** Relative gap between the largest spatial eigenvalue (*ν*_2_ = *ν*_3_) and the next one (*ν*_4_) (left axis), and the eigenvalue itself (right axis), from the exact expected coalescent times. In the non-equilibrium model the largest spatial eigenvalue flattens while the next keeps growing, collapsing the gap; in the equilibrium model the gap stays near 0.5.

Fig 6b shows that, unlike in the equilibrium case, this alignment is not monotonic in 1/*M*: it increases with 1/*M* up to a maximum near 1/*M* ≈ 0.4 and then decreases as migration weakens further. S6 Fig illustrates the same behavior in three PCA plots: at *M* = 25 the spatial structure is faintly resolved, at *M* = 2.5 the samples form a smooth grid aligned with geography, and at *M* = 0.25 they break into discrete clusters corresponding to individual demes, with the grid visibly distorted.

The declining ability of the two largest spatial modes (PC2/PC3) to reveal global spatial structure at low migration rates is a manifestation of an additional mechanism, also described by RMT, by which a PC can fail to align with its theoretical eigenvector even when the corresponding mode of structure is strong enough to be detected. The mechanism, which has not been discussed thus far, is the mixing of eigenvectors associated with closely spaced spikes. When two or more structure eigenvalues (spikes) lie within a small gap of one another, the corresponding PCs are no longer individually determined and each becomes a mixture of the theoretical eigenvectors of the group [15–17]. In our setting, PC2/PC3 no longer fully capture the global spatial signal when migration is weak, as part of it leaks into subsequent PCs as a result of the reduction in the gap between structure eigenvalues.

To show this, let 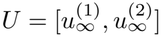 be the orthonormal basis of the subspace spanned by the two theoretical spatial eigenvectors of the equilibrium stepping-stone model, which represents global spatial structure. The squared magnitude of the projection of the *k*^th^ observed PC of the non-equilibrium model onto this subspace is 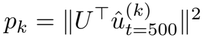, which is invariant to rotations within the subspace. If PC2/PC3 capture the global spatial signal, we expect *p*_2_ + *p*_3_ ≈ 2, and including further terms *p*_*m*_ for *m* > 3 should not increase the total. If the spatial signal leaks into subsequent PCs, we expect *p*_2_ + *p*_3_ < 2, with contributions from {*p*_*m*_ : *m* > 3} bringing the total closer to 2. Define 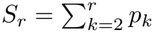 as the total spatial signal captured by PCs 2 to *r*. Fig 6c shows *S*_*r*_ as a function of 1/*M* for several values of *r*, revealing that at low migration rates the global spatial signal is not lost but redistributed over subsequent PCs. RMT predicts that such leakage occurs when the theoretical eigenvalues of a set of spikes lie close enough to one another [17]. We confirm that the gap between *ν*_3_ and *ν*_4_ indeed decreases in the non-equilibrium stepping-stone model at low migration rates, because *ν*_3_ stops increasing below a certain migration rate while *ν*_4_ continues to increase (Fig 6d, see S1 Text, Section A4 for how the theoretical eigenvalues are computed for the non-equilibrium stepping-stone model). In the equilibrium stepping-stone model, by contrast, the relative gap stays approximately constant, which is why this phenomenon is not observed there. This final experiment reveals an additional mechanism by which observed PCs can fail to represent the underlying axes of variation, where the signal is not lost, but spread across neighboring PCs, and can be recovered by considering them jointly.

## Discussion

The peculiarities associated with a method as pervasive as PCA in the context of population and statistical genetics deserve to be well understood. Previous work tackled two such questions: when is an axis of variation detectable, which requires its associated eigenvalue to separate from the bulk [1, 19], and how the resulting PCs should and should not be interpreted in the context of population history [2, 36]. In this paper, we build on a well-known result in RMT, that detectability does not necessarily imply accuracy. Even beyond the detectability threshold, an observed PC can remain imperfectly aligned with the true axis of variation. We quantify this misalignment for general demographic scenarios and sampling schemes, and find that, in addition to the strength of population structure, it is governed by how samples are distributed among populations, by differences in diversity between populations, and by how close in strength neighboring axes of variation are.

As a rule of thumb for two recently diverged populations that are evenly sampled, structure is detected once *F*_*ST*_ exceeds 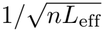, but reaching a cosine similarity of *ρ* = 0.9 requires an *F*_*ST*_ larger by a factor of 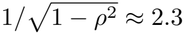 (Eq 26). Equivalently, at fixed *F*_*ST*_, Eq (26) shows that detection requires 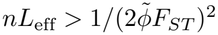, whereas a cosine similarity of *ρ* = 0.9 requires 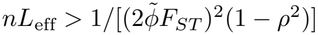, approximately five times larger. Samples and markers are interchangeable in this way only when 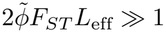. More generally, the squared cosine similarity cannot exceed 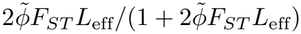 regardless how many individuals are sampled (Eq 21), so for very fine structure, the alignment is limited by the number of markers, and increasing the sample size beyond 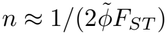 improves it only slightly. In addition, the sampling design can matter as much as the sample size. Since the *F*_*ST*_ required for a given level of alignment, (*F*_*ST*_)_*ρ*_, is proportional to 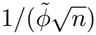 (Eq 26), sampling one population ten times more than the other (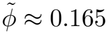 instead of 0.5) triples (*F*_*ST*_)_*ρ*_, and restoring it to its even-sampling value at the same sampling proportions would take about nine times as many individuals.

The utility of these results extends beyond quantifying PCA’s limitations in visualizing population structure. Another major use of PCA is the correction for population stratification in GWAS by including the top PCs as covariates in the regression [3]. If some of those PCs do not align perfectly with their underlying theoretical eigenvectors, residual stratification will remain even after regressing them out [23, 37]. Several approaches for regularized PCA have been proposed to compute PCs with better alignment to the true axes of variation for a given strength of structure, and these approaches could potentially reduce such residual stratification in GWAS [38–40]. A particularly useful application in the realm of GWAS is to be able to estimate the expected level of alignment just from the observed eigenvalues without any knowledge of the theoretical eigenvalues. This is possible because, above the threshold, the sample eigenvalue is a monotone function of the theoretical eigenvalue [15, 21], so the latter (and hence the expected alignment) can be recovered by inverting this relationship [41].

Even beyond GWAS, we suspect that other methods that are applied to the same sample covariance matrices will inherit the limitations of PCA described here. STRUCTURE and ADMIXTURE estimate ancestry proportions by fitting a low-rank approximation to the genotype matrix, which differs from the one fitted by PCA only in the constraints that are imposed on its factors [42–44]. We therefore expect them to inherit the limits similar to those we observe for PCs, where a source population can only be distinguished when the corresponding axis of variation is strong enough to be detected, and its ancestry proportions are accurately estimated only well beyond that point. Similarly, EEMS and FEEMS infer inhomogeneous migration surfaces from the same pairwise dissimilarities that underlie the sample covariance [22, 45], and we expect the detectability limit to appear in their case as a limit on the migration rates they can resolve. This remains a hypothesis for now, and perhaps a more general information-theoretic framework can make precise which limits are properties of the data rather than of the method.

Our theoretical results are derived for genotype matrices whose rows are haplotypes and whose columns are only mean-centered and normalized by the pooled heterozygosity, which is the setting in which the theoretical covariance matrix is a function of pairwise coalescent times alone. Our simulation experiments, in contrast, use diploid individuals, with and without per-locus standardization of the genotype matrix (where rare variants are filtered out in the case of per-locus standardization, which is closer to how PCA is applied in practice). The extension to diploid individuals is exact, and amounts to replacing *n* with 2*n* in the definition of 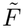. The theoretical predictions also carry over to standardized genotype matrices to good approximation in most of the cases we examined. Under standardization, however, the eigenvalues and eigenvectors of the theoretical covariance matrix are no longer expressible in closed form in terms of pairwise coalescent times, and are difficult to compute even numerically, so the evidence that our predictions carry over is empirical. We conjecture that they carry over because the part of the theoretical covariance matrix that depends on the joint site-frequency spectrum becomes negligible once rare variants are removed (see Mawass et al. [23] for more argumentation in support of this claim).

A fixed assumption in our analyses is that the SNPs represented by the columns of the genotype matrix are independent, whereas SNPs in real data are correlated because of LD. A particularly interesting phenomenon to characterize in that setting is that in which PCs correspond to complex LD structure rather than population structure [40]. This phenomenon fits naturally within the separable covariance framework, where LD makes the *L* × *L* covariance matrix between SNPs non-diagonal and endows it with spikes of its own. Spikes of the expected GRM and of the expected LD matrix both produce outliers in the spectrum of sample eigenvalues, through different mappings that depend on the aspect ratio [21], and a PC will reflect LD rather than population structure whenever an outlier induced by a spike of the expected LD matrix exceeds any of those induced by the spikes of the expected GRM. Moreover, we have invoked the separable covariance model as an approximation to the expected GRM, and it would be worthwhile to study more carefully the conditions under which the separability assumption fails, which our out-of-Africa example suggests can happen when populations differ strongly in diversity, and perhaps develop more accurate RMT results that are more appropriate for GRM-like covariance matrices.

Overall, our analysis of the analytically tractable cases presented here predicts a sharp detectability threshold followed by a gradual, quantifiable approach to alignment that is modulated by sampling design and population history. While PCA has long been understood to have varying strengths and weaknesses in population genetics, the results hopefully help users of PCA in further understanding its strengths and limitations.

## Data availability

The code used in this study is publicly available on GitHub (https://github.com/afselim0/PCALimitsPopGen).

## Acknowledgments

We thank Jeremy Berg and Walid Mawass for helpful feedback on the manuscript and insights regarding the effects of the choice of normalization. We also acknowledge a helpful early discussion with Alex Bloemendal and appreciation for his talk with Christina Chen “PCA and stratification in GWAS / A primer on random matrix theory” posted online.

## Disclosure on the use of generative AI tools

The authors used Claude Opus 5.5 and Claude Fable 5.1 (Anthropic). The tools were used to (i) assist in coding for the simulations, analyses, and figures via writing and refactoring; (ii) edit and reorganize parts of the text of the Introduction, Discussion, and Supporting Information; (iii) reorganize and polish the presentation of the proof in S1 Text, Section A1; and (iv) assist in the mathematical analysis in S1 Text, Section A3, where the tools helped derive the reduction of the general results of Ding and Yang to the setting considered here and the resulting approximations. The authors directed all uses of the tools, checked each step of the derivations in S1 Text, Sections A1 and A3, and verified the resulting expressions against numerical solutions and simulations. The authors reviewed and edited all AI-assisted content and take full responsibility for the contents of the article.

## Supporting information

**S1 Text. (A) Mathematical derivations and (B) supplementary methods and analyses.**

**S1 Fig. Effective number of loci in a genotype matrix with unnormalized columns**.

**S2 Fig. Verifying the sister-population eigenvalue expression under the recent Yoruba split scenario**.

**S3 Fig. Verifying the eigenvalue expression for the 1D and 2D stepping-stone models**.

**S4 Fig. Detecting spatial structure using PCA under stepping-stone models with sparse sampling**.

**S5 Fig. The effect of sparse sampling on distorting the spatial PCs in stepping-stone models.**

**S6 Fig. Detecting recent spatial structure using PCA**.

**S7 Fig. The equivalent of Fig 2 in the main text with per-locus normalization of genotype matrices, and SNPs with a minor allele frequency below** 0.05 **filtered out**.

**S8 Fig. The equivalent of Fig 3 in the main text with per-locus normalization of genotype matrices, and SNPs with a minor allele frequency below** 0.05 **filtered out**.

**S9 Fig. The equivalent of Fig 5 in the main text with per-locus normalization of genotype matrices, and SNPs with a minor allele frequency below** 0.05 **filtered out**.

## Notes

### Competing Interest Statement

The authors have declared no competing interest.

## References

1. Patterson N, Price AL, Reich D. Population Structure and Eigenanalysis. PLOS Genetics. 2006;2(12):e190. doi:10.1371/journal.pgen.0020190.

2. McVean G. A Genealogical Interpretation of Principal Components Analysis. PLOS Genetics. 2009;5(10):e1000686. doi:10.1371/journal.pgen.1000686.

3. Price AL, Patterson NJ, Plenge RM, Weinblatt ME, Shadick NA, Reich D. Principal Components Analysis Corrects for Stratification in Genome-Wide Association Studies. Nature Genetics. 2006;38(8):904–9. doi:10.1038/ng1847.

4. Sul JH, Martin LS, Eskin E. Population Structure in Genetic Studies: Confounding Factors and Mixed Models. PLOS Genetics. 2018;14(12):e1007309. doi:10.1371/journal.pgen.1007309.

5. Edwards AWF, Cavalli-Sforza LL. A Method for Cluster Analysis. Biometrics. 1965;21(2):362–75. doi:10.2307/2528096.

6. Menozzi P, Piazza A, Cavalli-Sforza L. Synthetic Maps of Human Gene Frequencies in Europeans. Science. 1978;201(4358):786–92. doi:10.1126/science.356262.

7. Cavalli-Sforza LL, Menozzi P, Piazza A. Demic Expansions and Human Evolution. Science. 1993;259(5095):639–46. doi:10.1126/science.8430313.

8. Cavalli-Sforza LL, Menozzi P, Piazza A. The History and Geography of Human Genes: Abridged Paperback Edition. Princeton University Press; 1994. doi:10.2307/j.ctv301gjp.

9. Galinsky KJ, Bhatia G, Loh PR, Georgiev S, Mukherjee S, Patterson NJ, et al. Fast Principal-Component Analysis Reveals Convergent Evolution of ADH1B in Europe and East Asia. The American Journal of Human Genetics. 2016;98(3):456–72. doi:10.1016/j.ajhg.2015.12.022.

10. Abraham G, Qiu Y, Inouye M. FlashPCA2: Principal Component Analysis of Biobank-Scale Genotype Datasets. Bioinformatics. 2017;33(17):2776–8. doi:10.1093/bioinformatics/btx299.

11. Agrawal A, Chiu AM, Le M, Halperin E, Sankararaman S. Scalable Probabilistic PCA for Large-Scale Genetic Variation Data. PLOS Genetics. 2020;16(5):e1008773. doi:10.1371/journal.pgen.1008773.

12. Novembre J, Peter BM. Recent Advances in the Study of Fine-Scale Population Structure in Humans. Current Opinion in Genetics & Development. 2016;41:98–105. doi:10.1016/j.gde.2016.08.007.

13. Anderson-Trocmé L, Nelson D, Zabad S, Diaz-Papkovich A, Kryukov I, Baya N, et al. On the Genes, Genealogies, and Geographies of Quebec. Science. 2023;380(6647):849–55. doi:10.1126/science.add5300.

14. Johnstone IM, Paul D. PCA in High Dimensions: An Orientation. Proceedings of the IEEE. 2018;106(8):1277–92. doi:10.1109/JPROC.2018.2846730.

15. Paul D. Asymptotics of sample eigenstructure for a large dimensional spiked covariance model. Statistica Sinica. 2007;17(4):1617–42.

16. Benaych-Georges F, Nadakuditi RR. The eigenvalues and eigenvectors of finite, low rank perturbations of large random matrices. Advances in Mathematics. 2011;227(1):494–521. doi:10.1016/j.aim.2011.02.007.

17. Bloemendal A, Knowles A, Yau HT, Yin J. On the principal components of sample covariance matrices. Probability Theory and Related Fields. 2016;164(1–2):459–552. doi:10.1007/s00440-015-0616-x.

18. Ma J, Amos CI. Theoretical Formulation of Principal Components Analysis to Detect and Correct for Population Stratification. PLOS ONE. 2010;5(9):e12510. doi:10.1371/journal.pone.0012510.

19. Bryc K, Bryc W, Silverstein JW. Separation of the Largest Eigenvalues in Eigenanalysis of Genotype Data from Discrete Subpopulations. Theoretical Population Biology. 2013;89:34–43. doi:10.1016/j.tpb.2013.08.004.

20. Baik J, Ben Arous G, Péché S. Phase Transition of the Largest Eigenvalue for Nonnull Complex Sample Covariance Matrices. The Annals of Probability. 2005;33(5):1643–97. doi:10.1214/009117905000000233.

21. Ding X, Yang F. Spiked Separable Covariance Matrices and Principal Components. The Annals of Statistics. 2021;49(2):1113–38. doi:10.1214/20-AOS1995.

22. Petkova D, Novembre J, Stephens M. Visualizing Spatial Population Structure with Estimated Effective Migration Surfaces. Nature Genetics. 2016;48(1):94–100. doi:10.1038/ng.3464.

23. Mawass W, Blanc J, Selim A, Berg J. The Limits of PCA: The Origin and Propagation of Residual Confounding in GWAS; 2026. In preparation.

24. Patterson N, Moorjani P, Luo Y, Mallick S, Rohland N, Zhan Y, et al. Ancient Admixture in Human History. Genetics. 2012;192(3):1065–93. doi:10.1534/genetics.112.145037.

25. Peter BM. Admixture, Population Structure, and F-Statistics. Genetics. 2016;202(4):1485–501. doi:10.1534/genetics.115.183913.

26. Slatkin M. Inbreeding coefficients and coalescence times. Genetical Research. 1991;58(2):167–75. doi:10.1017/S0016672300029827.

27. Bai Z, Yao J. On Sample Eigenvalues in a Generalized Spiked Population Model. Journal of Multivariate Analysis. 2012;106:167–77. doi:10.1016/j.jmva.2011.10.009.

28. Kish L. Survey Sampling. New York: John Wiley & Sons; 1965.

29. Goddard ME, Hayes BJ, Meuwissen THE. Using the genomic relationship matrix to predict the accuracy of genomic selection. Journal of Animal Breeding and Genetics. 2011;128:409–21. doi:10.1111/j.1439-0388.2011.00964.x.

30. Gutenkunst RN, Hernandez RD, Williamson SH, Bustamante CD. Inferring the Joint Demographic History of Multiple Populations from Multidimensional SNP Frequency Data. PLOS Genetics. 2009;5(10):e1000695. doi:10.1371/journal.pgen.1000695.

31. Adrion JR, Cole CB, Dukler N, Galloway JG, Gladstein AL, Gower G, et al. A community-maintained standard library of population genetic models. eLife. 2020 jun;9:e54967. Available from: https://doi.org/10.7554/eLife.54967. doi:10.7554/eLife.54967.

32. Wright S. Isolation by Distance. Genetics. 1943;28(2):114–38. doi:10.1093/genetics/28.2.114.

33. Slatkin M. Gene Flow and the Geographic Structure of Natural Populations. Science. 1987;236(4803):787–92. doi:10.1126/science.3576198.

34. Bradburd GS, Ralph PL. Spatial Population Genetics: It’s About Time. Annual Review of Ecology, Evolution, and Systematics. 2019;50:427–49. doi:10.1146/annurev-ecolsys-110316-022659.

35. Novembre J, Johnson T, Bryc K, Kutalik Z, Boyko AR, Auton A, et al. Genes Mirror Geography within Europe. Nature. 2008;456(7218):98–101. doi:10.1038/nature07331.

36. Novembre J, Stephens M. Interpreting Principal Component Analyses of Spatial Population Genetic Variation. Nature Genetics. 2008;40(5):646–9. doi:10.1038/ng.139.

37. Mathieson I, McVean G. Differential confounding of rare and common variants in spatially structured populations. Nature Genetics. 2012;44(3):243–6. doi:10.1038/ng.1074.

38. Lee S, Zou F, Wright FA. Convergence and prediction of principal component scores in high-dimensional settings. The Annals of Statistics. 2010;38(6):3605–29. doi:10.1214/10-AOS821.

39. Donoho D, Gavish M, Johnstone I. Optimal shrinkage of eigenvalues in the spiked covariance model. The Annals of Statistics. 2018;46(4):1742–78. doi:10.1214/17-AOS1601.

40. Privé F, Luu K, Blum MGB, McGrath JJ, Vilhjálmsson BJ. Efficient toolkit implementing best practices for principal component analysis of population genetic data. Bioinformatics. 2020;36(16):4449–57. doi:10.1093/bioinformatics/btaa520.

41. Dey R, Lee S. Asymptotic properties of principal component analysis and shrinkage-bias adjustment under the generalized spiked population model. Journal of Multivariate Analysis. 2019;173:145–64. doi:10.1016/j.jmva.2019.02.007.

42. Pritchard JK, Stephens M, Donnelly P. Inference of Population Structure Using Multilocus Genotype Data. Genetics. 2000;155(2):945–59.

43. Alexander DH, Novembre J, Lange K. Fast Model-Based Estimation of Ancestry in Unrelated Individuals. Genome Research. 2009;19(9):1655–64.

44. Engelhardt BE, Stephens M. Analysis of Population Structure: A Unifying Framework and Novel Methods Based on Sparse Factor Analysis. PLOS Genetics. 2010;6(9):e1001117. doi:10.1371/journal.pgen.1001117.

45. Marcus J, Ha W, Barber RF, Novembre J. Fast and Flexible Estimation of Effective Migration Surfaces. eLife. 2021;10:e61927. doi:10.7554/eLife.61927.

